# Intravital imaging reveals intermittent sperm transport and luminal dynamics in the mouse testis and proximal epididymis

**DOI:** 10.64898/2026.12.11.773408

**Authors:** Shutong Liu, Takafumi Sakai, Gefei Cao, Kanon Akiyama, Takuya Omotehara, Masahiro Itoh, Seiji Takashima, Tsuyoshi Hirashima

## Abstract

Before acquiring progressive motility, sperm are transported by luminal fluid, yet how this process takes place within living reproductive tissues remains poorly understood. Here, using intravital two-photon microscopy and quantitative image analysis, we characterize sperm transport and associated tissue dynamics in mouse seminiferous tubules and the epididymal initial segment. In seminiferous tubules, contractions coincide with sperm flagellar reorientation, with distinct responses between convoluted and relatively straight regions. Released sperm pass intermittently as clusters at an average speed of 94 µm per second, while quantitative nematic analysis reveals transient disruption of sperm alignment associated with local epithelial deformation. In the epididymal initial segment, rhythmic luminal expansion-contraction occurs at approximately three cycles per minute, and sperm passage transitions from intermittent, directionally biased episodes proximally to more persistent occupancy and bidirectional movement distally. These findings quantitatively reveal spatially heterogeneous sperm transport closely associated with the mechanical dynamics of reproductive tissues.

**SIGNIFICANCE STATEMENT:** Before acquiring the ability to swim effectively, sperm rely on luminal fluid for transport through the male reproductive tract. However, their movement within living tissues remains poorly understood. Using intravital two-photon microscopy in mice, we directly visualize sperm passage through seminiferous tubules and the epididymal initial segment. Quantitative imaging reveals intermittent transport of sperm clusters, contraction-associated changes in sperm alignment, and region-specific transport dynamics accompanied by luminal deformation. These findings challenge the conventional picture of continuous sperm transport through passive ducts and highlight the importance of interactions between luminal flow and tissue mechanics in male reproductive physiology.

## INTRODUCTION

Gamete transport in mammalian reproduction arises from coordinated interactions among gametes, luminal fluids, and surrounding reproductive tissues (1). In the female reproductive tract, fluid secretion, ciliary beating, and muscular contractions contribute to the transport of spermatozoa, oocytes, and embryos, with their relative roles varying across anatomical regions and reproductive stages (2–6). Similarly, in the male reproductive tract, luminal fluid flow and ductal contractility facilitate sperm transport at successive stages of their development and maturation (7–10). Thus, reproductive ducts are not simply passive conduits but mechanically dynamic environments in which tissue deformation and luminal flow are closely interconnected. Understanding these dynamics is essential for elucidating how gametes are transported under physiological conditions.

Spermatozoa are produced within the seminiferous tubules and released from the seminiferous epithelium through spermiation (11). They are subsequently transported through the rete testis and efferent ductules into the epididymis, where they undergo functional maturation and progressively acquire the capacity for effective swimming (12–14). Before acquiring substantial progressive motility, spermatozoa must be carried predominantly by luminal fluid flow. This transport is supported by fluid secretion from Sertoli cells and contractions of peritubular myoid cells, while ciliary beating and fluid reabsorption in the efferent ductules help maintain sperm suspension and regulate the luminal environment (7, 8, 15). Although these processes provide the physical basis for passive sperm transport, how they collectively organize the movement of immature sperm within living reproductive tissues remains incompletely understood.

Recent advances in live imaging have begun to reveal the dynamics underlying sperm transport in the male reproductive tract. Fleck et al. (8) demonstrated that ATP-mediated contractions of peritubular myoid cells promote the movement of luminal contents through seminiferous tubules. Kanazawa et al. (16) further observed repeated reversals in the orientation of sperm flagella attached to the seminiferous epithelium, suggesting dynamic changes in the local luminal environment. Intravital optical coherence tomography (OCT) subsequently enabled quantitative characterization of testicular and epididymal contractions and associated luminal transport at the tissue scale (17), while intravital fluorescence imaging revealed cell-type-specific calcium signaling dynamics within seminiferous tubules (18). Despite these advances, several aspects of sperm transport remain unresolved. In particular, whether flagellar movements persist between contractions and how their reorientation relates to tubular contractility remain unclear. Moreover, although luminal movement has been observed, the dynamic passage of identifiable, released sperm through seminiferous tubules has not been characterized in comparable detail. Whether sperm are transported continuously or intermittently, how they are spatially organized during passage, and how their movement relates to deformation of the surrounding epithelium therefore remain important questions.

These questions also extend to the epididymal initial segment (IS), where sperm first enter the epididymal duct and encounter a specialized epithelial environment essential for subsequent maturation (13, 19). Previous studies have demonstrated spontaneous contractions in isolated epididymal ducts (20, 21), while intravital imaging has revealed dynamic epithelial cell behavior in the IS (22) and regional differences in contraction dynamics across the epididymis (17). However, to our knowledge, sperm passage specifically through the IS has not yet been directly characterized in vivo. In particular, how the IS lumen deforms over time, whether immature sperm pass continuously or intermittently, and how their transport patterns vary along the duct remain unknown. Resolving these dynamics would advance our understanding of sperm transport during the earliest stages of epididymal maturation.

Here, we used intravital two-photon fluorescence microscopy and quantitative image analysis to investigate sperm transport in mouse seminiferous tubules and the epididymal IS. We characterized sperm flagellar dynamics in relation to tubular contractions, directly visualized the intermittent passage of sperm clusters and other luminal materials, and examined changes in sperm alignment associated with epithelial deformation. We further quantified rhythmic luminal expansion-contraction dynamics and regional differences in sperm passage within the IS. Our findings reveal the spatiotemporal organization of immature sperm transport in vivo and its close association with the dynamics of surrounding reproductive tissues.

## RESULTS

### Intravital imaging reveals luminal dynamics and contraction-associated sperm reorientation in seminiferous tubules

To investigate sperm dynamics within the lumen of seminiferous tubules, we performed intravital two-photon excitation microscopy of mouse testes using Pax2-LynVenus reporter mice (**Fig. 1A**). In these mice, plasma membrane-targeted Venus labels the male reproductive tract and postmeiotic germ cells, including sperm flagella (10, 16, 23). Three-dimensional imaging allowed us to visualize the organization of seminiferous tubules and sperm flagella extending from the apical surface of the seminiferous epithelium into the lumen (**Fig. 1B**). To capture their dynamics with higher temporal resolution, we subsequently performed time-lapse imaging at a single optical plane.

**Figure 1.**
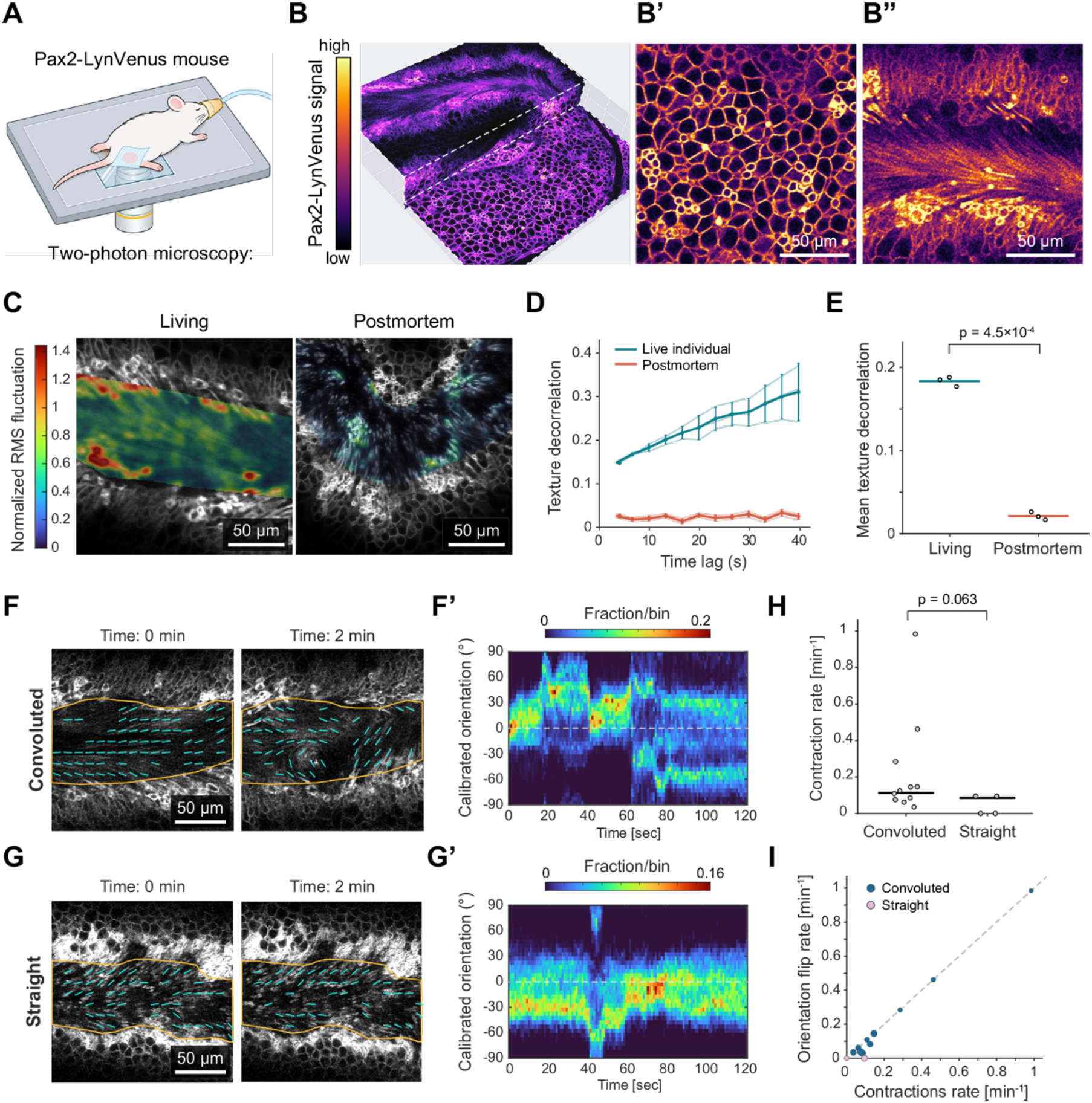
In vivo sperm flagellar fluctuations and contraction-associated reorientation in seminiferous tubules. (A) Schematic illustration of the experimental setup for intravital two-photon excitation microscopy of seminiferous tubules in Pax2-LynVenus mice. The testis was positioned on a coverslip for imaging. (B-B”) Representative three-dimensional reconstruction of a seminiferous tubule in a Pax2-LynVenus mouse (B), with magnified views showing the cellular organization of the seminiferous epithelium (B’) and sperm flagella extending from the apical epithelial surface into the lumen (B”). Pseudocolour indicates Pax2-LynVenus fluorescence intensity. Scale bars, 50 µm. (C) Representative intravital two-photon images of seminiferous tubules in living and postmortem mice. Pseudocolour maps indicate normalized root-mean-square (RMS) fluctuations in luminal fluorescence intensity. Scale bars, 50 µm. (D) Temporal decorrelation of luminal sperm texture as a function of time lag in living and postmortem conditions, quantified as one minus the Pearson correlation coefficient between images separated by the indicated time lag. Lines and error bars indicate mean ± standard deviation (s.d.), N=3. (E) Mean texture decorrelation averaged over the time lags approximately corresponding to 3.3–16.5 sec. Circles represent individual recordings; horizontal bars indicate mean values. N=3, two-tailed paired t-test, p=4.5×10^−4^. (F–G′) Representative time-lapse images of convoluted (F) and straight (G) seminiferous tubules, with corresponding temporal distributions of local sperm orientation (F′ and G′). Cyan lines indicate local sperm orientation, orange outlines mark the luminal boundaries, and colour maps show the fraction of measured orientations within each angular bin (-90–90°), with angles calibrated relative to the local tubule axis. Scale bars, 50 µm. (H) Contraction rates in convoluted and straight seminiferous tubules. Circles represent individual recordings; horizontal bars indicate pooled rates calculated from total contraction counts divided by total observation time. n=11, N=7 for convoluted and n=4, N=3 for straight tubules, Welch’s t-test, p = 0.063. (I) Relationship between contraction rate and sperm orientation-flip rate in individual recordings. Each circle represents one recording, coloured according to tubule type. The grey dashed line indicates the identity line. Pearson correlation coefficient, r=0.991, n=11, N=7 for convoluted and n=4, N=3 for straight tubules.

In living mice, sperm flagella attached to the seminiferous epithelium exhibited persistent, small-amplitude fluctuations, even during intervals without apparent seminiferous tubule contractions (**Fig. 1C; Video 1**). To determine whether these movements reflected physiological luminal dynamics, we compared fluorescence fluctuations between living and postmortem conditions. Maps of temporal fluorescence intensity fluctuations revealed persistent changes in luminal fluorescence patterns in living mice, whereas these fluctuations were markedly reduced in postmortem testes (**Fig. 1C**). To quantify these temporal changes, we calculated the decorrelation of luminal fluorescence patterns between images separated by different time intervals. In living mice, image decorrelation increased with time lag, whereas it remained low and nearly constant in postmortem testes (**Fig. 1D**), indicating persistent fluctuations in luminal fluorescence patterns under physiological conditions. Consistently, mean decorrelation was higher in living than in postmortem testes (**Fig. 1E**). Given the limited intrinsic motility of spermatozoa before epididymal maturation, these observations suggest that fluctuations of sperm flagella attached to the seminiferous epithelium reflect passive responses to luminal fluid motion. This provides an indirect indicator of local flow dynamics even between apparent tubule contractions.

Previous intravital imaging revealed repeated reversals in the orientation of sperm flagella attached to the seminiferous epithelium (16). However, whether these changes are associated with seminiferous tubule contractions remains unclear. We therefore examined the temporal relationship between tubular contractions and flagellar orientation in convoluted and straight seminiferous tubules. In convoluted tubules, contractions were accompanied by pronounced changes in sperm flagellar orientation (**Fig. 1F; Video 2**). Quantification of local flagellar orientation relative to the longitudinal tubule axis revealed repeated orientation changes coinciding with contraction events (**Fig. 1F′**). By contrast, flagellar orientation remained relatively stable in straight tubules, despite detectable contractions (**Fig. 1G,G′; Video 3**).

To further examine this relationship, we quantified contraction rates and sperm orientation-flip rates in individual recordings. Contraction rates were broadly comparable between convoluted and straight tubules (**Fig. 1H**). Across all recordings, orientation-flip rates showed a strong positive correlation with contraction rates (Pearson’s r = 0.991; **Fig. 1I**), supporting an association between tubular contractile activity and sperm reorientation. Together, these observations indicate that sperm flagella undergo persistent small-scale movements between contractions, whereas more pronounced changes in their orientation are associated with tubular contractions. The distinct responses observed in convoluted and straight tubules further suggest that the relationship between tubular contractions and sperm flagellar reorientation varies between these regions.

### Sperm clusters and epithelial fragments are intermittently transported through the lumen of seminiferous tubules

We next examined the transport of released sperm within convoluted seminiferous tubules. Intravital imaging revealed that sperm occasionally passed through the lumen as clusters rather than as isolated cells (**Fig. 2A,A′; Video 4**). In a representative recording, a reversal in local luminal flow, associated with tubular contraction, preceded the entry of a sperm cluster into the imaging field. The cluster subsequently travelled through the lumen over several seconds (**Fig. 2A,A’**). Quantification of sperm-cluster displacement revealed considerable variation in transport speed, with a mean of approximately 94 ± 46 µm/s (mean ± s.d.; **Fig. 2B**). However, such passage events were infrequently observed. Across 14 time-lapse recordings spanning a cumulative observation period of 257 min, sperm passage was detected in only two recordings. No sperm passage was detected in the remaining 12 recordings, covering 250 min. Thus, although small-scale flagellar fluctuations were consistently observed, direct transport of released sperm clusters was only occasionally captured during intravital imaging.

**Figure 2.**
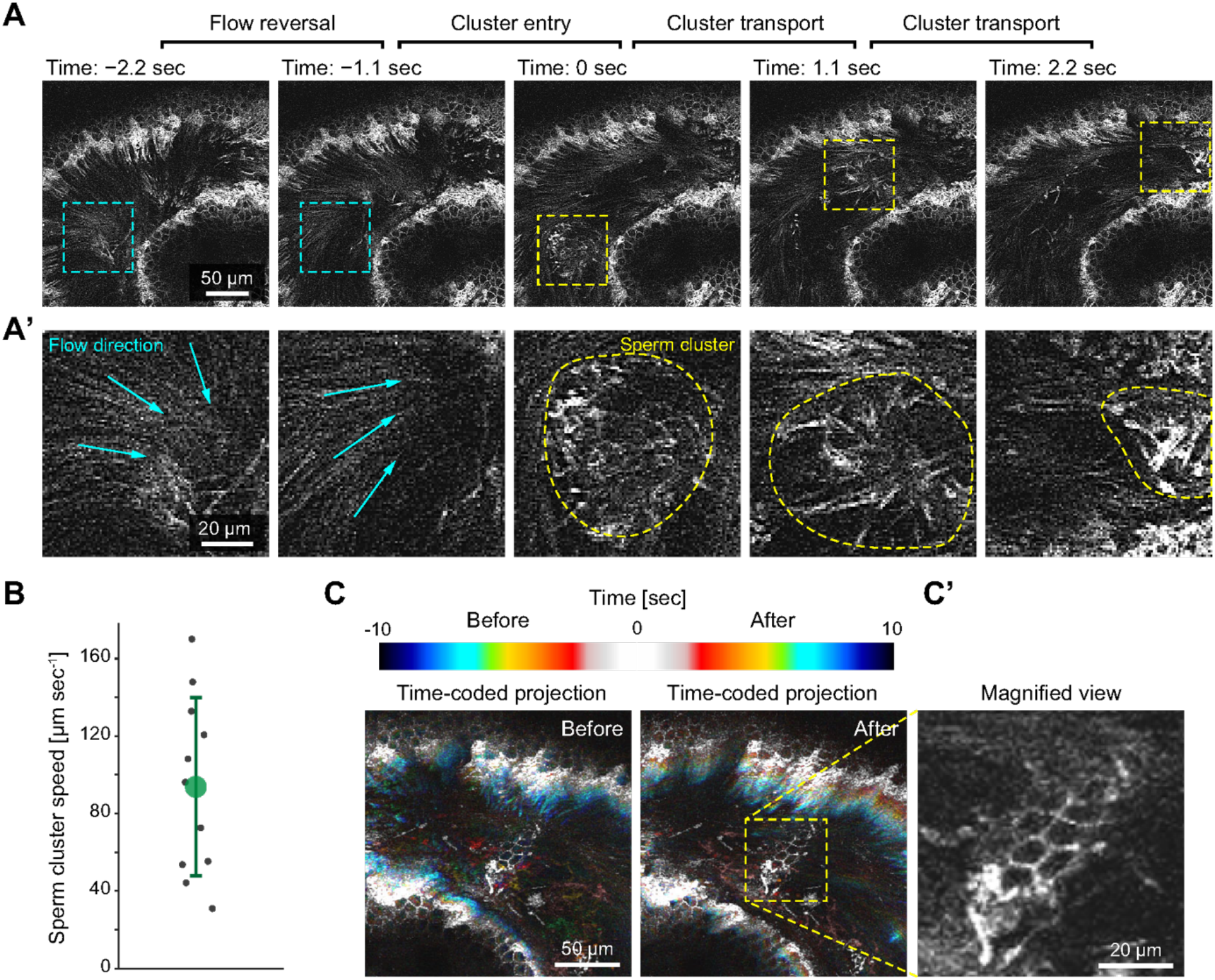
Intermittent transport of sperm clusters and epithelial fragments through seminiferous tubules. (A,A′) Representative time-lapse images showing the passage of a sperm cluster through the lumen of a convoluted seminiferous tubule. A contraction-associated reversal in local luminal motion precedes cluster entry and subsequent transport (A). Magnified views of the indicated square regions are shown in (A’). Cyan arrows indicate the apparent direction of luminal motion, and yellow dashed outlines indicate the sperm cluster. Time is relative to cluster entry (t=0 sec). Scale bars, 50 µm (A) and 20 µm (A’). (B) Transport speeds of sperm clusters measured from intravital recordings. Circles represent individual speed measurements (n=11, N=3); the large circle and error bars indicate mean ± standard deviation (s.d.). (C,C′) Representative time-coded projections showing the passage of epithelial fragments through the seminiferous tubule lumen (C). Colour indicates the temporal progression of luminal boundary changes during the 10 s before and after fragment passage (t=0 sec), revealing luminal expansion before passage and narrowing afterwards. Magnified view of the indicated region showing epithelial fragments within the lumen (C’). Scale bars, 50 µm (C) and 20 µm (C’).

In addition to sperm clusters, we observed the transport of epithelial fragments through the seminiferous tubule lumen (**Fig. 2C,C’; Video 5**). Time-coded projections revealed dynamic changes in luminal morphology, with local widening of the lumen before the fragments passed through the region, followed by narrowing after their passage (**Fig. 2C**). This sequence indicates that the lumen behaves as a deformable conduit, undergoing transient expansionand subsequent narrowing during the transport of luminal material. Notably, the widening preceding fragment passage suggests that luminal expansion is not simply caused by the physical presence of the fragments, but may reflect local fluid pressure changes that deform the surrounding epithelium and facilitate their passage.

### Transient defects in luminal sperm alignment accompany epithelial deformation

Beyond the intermittent transport of sperm clusters and epithelial fragments, we examined how sperm are spatially organized within the seminiferous tubule lumen. From a physical perspective, collections of elongated objects can exhibit nematic order, characterized by local alignment without a defined head-to-tail direction. Disruptions in this orientational organization can generate topological defects, around which the local orientation varies continuously but cannot be defined at the defect core (24, 25). In cellular systems, such defects have been associated with collective movements and localized mechanical responses, including cell extrusion in epithelial tissues (26, 27). However, whether comparable orientational structures occur among luminal sperm within seminiferous tubules remains unclear.

To investigate this possibility, we mapped the local orientation of sperm within the seminiferous tubule lumen using image-based nematic analysis. We observed that initially aligned sperm underwent pronounced local reorientation, generating a spatially heterogeneous orientation field (**Fig. 3A; Video 6**). During this transition, the orientation field exhibited a characteristic comet-like configuration consistent with a +1/2 nematic topological defect (**Fig. 3A**, red circle). This disrupted configuration was transient, with the sperm subsequently recovering their initial alignment. These observations suggest that luminal sperm organization can undergo reversible transitions between aligned and locally disordered states.

**Figure 3.**
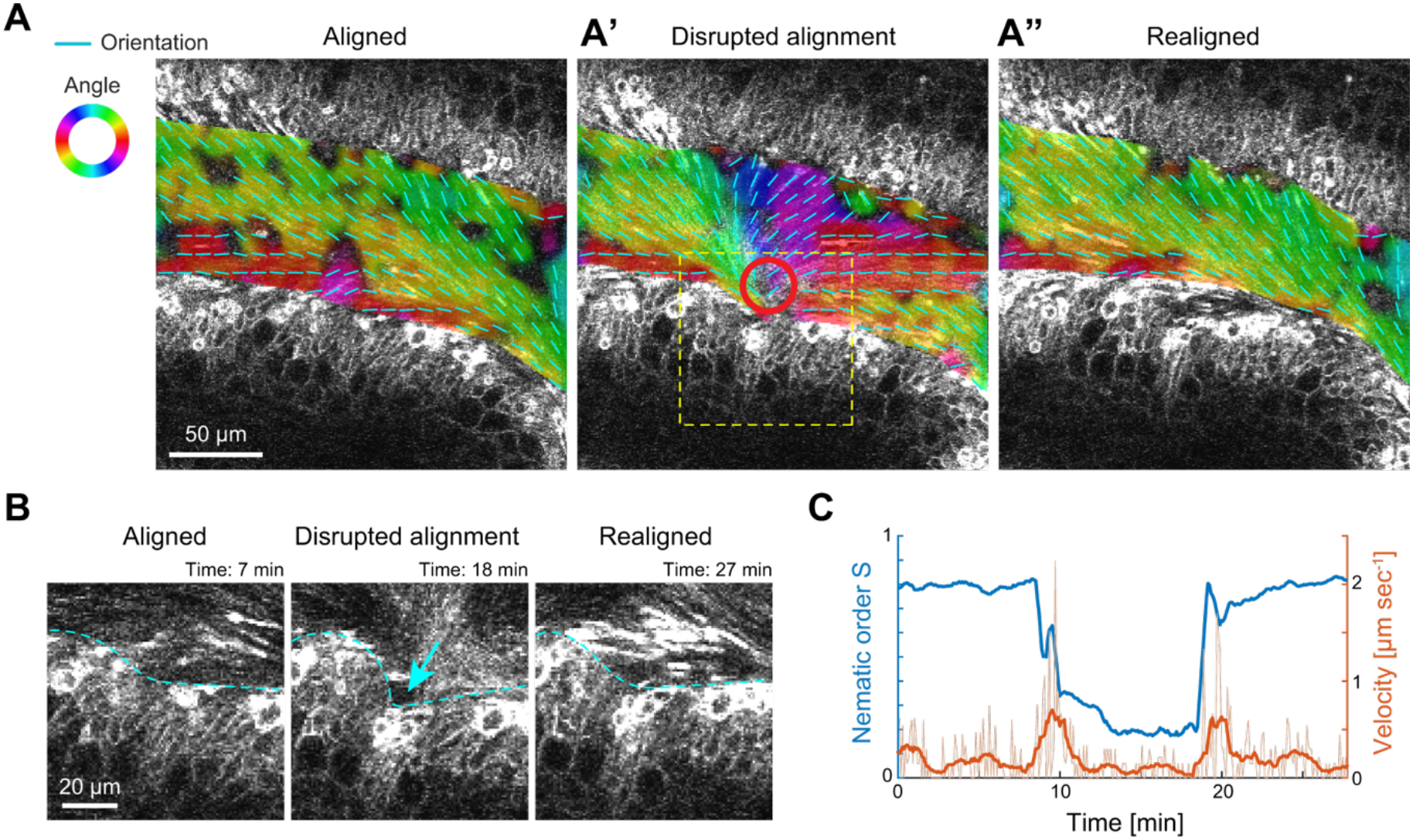
Transient disruption of luminal sperm alignment and associated epithelial remodelling. (A-A”) Representative time-lapse images showing transient disruption and subsequent recovery of sperm alignment within the seminiferous tubule lumen. Pseudocolour indicates local sperm orientation according to the colour wheel, and cyan lines represent local orientation axes. The red circle indicates a putative +1/2 nematic topological defect emerging during the disruption of alignment. The yellow dashed box indicates the region shown in B. Scale bar, 50 µm. (B) Magnified time-lapse images showing transient deformation of the luminal boundary associated with disrupted sperm alignment and its subsequent recovery. Cyan dashed lines indicate the luminal boundary, and the cyan arrow highlights the localized deformation. Time stamps indicate elapsed time from the beginning of imaging. Scale bar, 20 µm. (C) Temporal evolution of nematic order (S, blue) and the velocity of a tracked epithelial feature (orange) near the putative +1/2 defect shown in A. Nematic order ranges from 0 (disordered orientation) to 1 (perfect alignment). Thin and thick orange lines indicate instantaneous and smoothed velocities, respectively.

Interestingly, the disruption of sperm alignment was accompanied by localized deformation and remodelling of the seminiferous epithelium (**Fig. 3B; Video 6**). Magnified time-lapse images revealed a transient displacement of the luminal boundary near the putative defect, followed by recovery of its original configuration. To examine the temporal relationship between sperm alignment and epithelial movement, we quantified the nematic order parameter (S) and tracked the displacement of an epithelial feature near the defect. Nematic order decreased markedly during the disruption of alignment and subsequently recovered, whereas epithelial feature velocity exhibited transient peaks around the onset of disruption and subsequent realignment (**Fig. 3C**). Thus, changes in sperm orientational order were temporally associated with localized epithelial movement.

Together, these observations reveal that luminal sperm alignment is dynamically reorganized in association with seminiferous epithelial remodelling. The transient emergence of a defect-like configuration suggests a possible link between the spatial organization of luminal sperm and the mechanical dynamics of the surrounding seminiferous epithelium.

### The epididymal initial segment exhibits rhythmic luminal deformation and localized epithelial dynamics

Following their transport through the seminiferous tubules, spermatozoa pass through the rete testis and efferent ductules before entering the initial segment (IS) of the epididymis, where multiple upstream pathways converge into a single convoluted duct (13, 14). The IS is characterized by a relatively low sperm concentration compared with more distal epididymal regions, reflecting its role in the early stages of sperm maturation and luminal fluid regulation (9, 28). Histological examination of the proximal epididymis confirms that spermatozoa were sparsely distributed within the IS lumen, whereas they were more densely accumulated in the proximal caput (**Fig. 4A**). Within the IS, spermatozoa were not uniformly distributed but occasionally appeared as small clusters separated by largely sperm-free luminal regions (**Fig. 4A’,A”**). These observations raised the question of how luminal contents are transported through this relatively sparsely populated duct.

**Figure 4.**
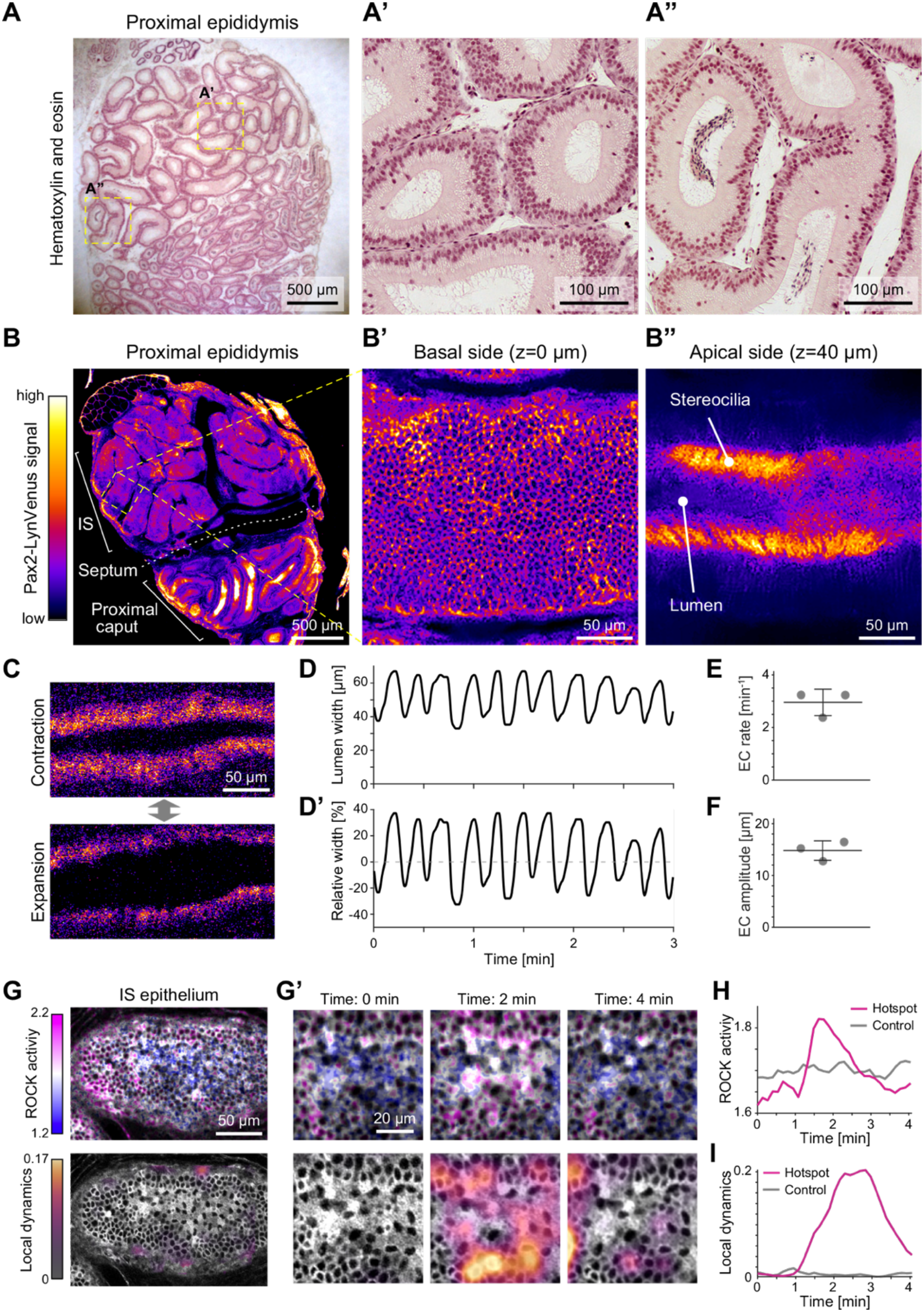
Rhythmic luminal expansion-contraction in the epididymal initial segment. (A–A”) Representative haematoxylin and eosin-stained sections of the proximal epididymis, showing sparse luminal spermatozoa in the IS compared with the proximal caput. Magnified views of the regions indicated by yellow dashed boxes in (A) show largely sperm-free luminal spaces (A’) and occasional clusters of spermatozoa (A”). Scale bars, 500 µm (A) and 100 µm (A’,A”). (B–B”) Representative fluorescence images of the proximal epididymis in Pax2-LynVenus mice. The IS and proximal caput are indicated, together with the septum separating these regions (B). Magnified views of the IS (yellow dashed box) at the basal (z=0 µm, B’) and apical (z=40 µm, B”) imaging planes reveal epithelial organization at different depths. Stereocilia lining the luminal surface and the lumen are indicated in (B”). Pseudocolour represents Pax2-LynVenus fluorescence intensity. Scale bars, 500 µm (B) and 50 µm (B’,B”). (C) Representative time-lapse images showing contraction and expansion of the IS lumen. Scale bar, 50 µm. (D,D′) Representative time series of apparent luminal width (D) and its relative change (D′), quantified from opposing luminal boundaries. Repeated narrowing and widening indicate rhythmic luminal expansion-contraction. (E,F) Rate (E) and amplitude (F) of luminal expansion-contraction cycles in the IS. Circles represent individual recordings (N=3); horizontal bars and error bars indicate mean ± standard deviation (s.d.). (G,G′) Representative images showing ROCK activity and local tissue dynamics in the IS epithelium (G), with corresponding time-lapse images at the indicated time points (G′). Local tissue dynamics were visualized by colour-coded changes in CFP fluorescence texture, reflecting local alterations in epithelial organization. Scale bars, 50 µm (G) and 20 µm (G′). (H,I) Temporal changes in ROCK activity (H) and local tissue dynamics (I) in the hotspot and control region. The ROCK hotspot was identified automatically from the spatial distribution of ROCK activity changes, and the control region was selected from distant tissue with comparable baseline fluorescence characteristics. Local tissue dynamics were quantified by temporal decorrelation of CFP fluorescence texture within local image neighborhoods, following correction for global image fluctuations.

To investigate the underlying luminal dynamics, we performed intravital two-photon imaging using Pax2-LynVenus mice. Three-dimensional imaging distinguished the IS from the adjacent proximal caput, revealing their different luminal sperm distributions (**Fig. 4B**). At higher magnification, optical sections of the IS showed prominent membrane-associated fluorescence along epithelial cell boundaries at the basal plane, whereas the apical plane revealed densely packed stereocilia lining the lumen (**Fig. 4B**). This spatial organization enabled direct visualization of the luminal boundary and its movements over time.

Time-lapse imaging revealed repeated expansion and contraction of the IS lumen, characterized by alternating narrowing and widening of the space between opposing epithelial surfaces (**Fig. 4C; Video 7**). To quantify these dynamics, we tracked the luminal interfaces defined by the apical stereocilia-associated fluorescence and measured their separation as the apparent luminal width from the time-lapse imaging data. The resulting time series revealed repeated, approximately rhythmic oscillations in luminal width, characterized by gradual narrowing and widening throughout the observation period (**Fig. 4D,D’**). These oscillations persisted throughout the observation period, with an average expansion-contraction (EC) frequency of 2.96 ± 0.51 min^−1^ and a mean contraction amplitude of 14.8 ± 1.9 µm (mean ± s.d.; **Fig. 4E,F**). Thus, the IS lumen undergoes sustained rhythmic changes in geometry even where luminal spermatozoa are relatively scarce.

Epididymal contractions are primarily driven by the surrounding smooth muscle (20, 21), involving ROCK-mediated actomyosin contractility (29, 30), as we recently demonstrated in the vas deferens (10). However, whether the epididymal epithelium also contributes to local luminal deformation remains unclear. To explore this possibility, we performed intravital imaging using ROCK FRET biosensor mice (31, 32). Although the thin periductal smooth muscle layer could not be reliably resolved for quantitative ROCK activity measurements under our imaging conditions, the biosensor enabled visualization of ROCK activity within the IS epithelium (**Fig. 4G**). In parallel, we quantified local tissue dynamics from temporal changes in fluorescence texture, providing an image-based measure of epithelial reorganization that may reflect cellular displacement and deformation (**Fig. 4G**). Time-lapse imaging revealed transient ROCK activation in a localized epithelial region, accompanied by pronounced changes in tissue organization within the same region (**Fig. 4G’; Video 8**).

Quantitative analysis further revealed distinct temporal responses between the activated region (hotspot) and a distant control region. ROCK activity within the hotspot increased transiently before returning toward its initial level, whereas the control region showed relatively small fluctuations (**Fig. 4H**). Local tissue dynamics also increased prominently within the hotspot but remained low in the control region (**Fig. 4I**). Notably, the increase in local tissue dynamics followed the onset of ROCK activation and remained elevated during the subsequent decline in ROCK activity, indicating a temporal association between ROCK signalling and epithelial reorganization.

Together, these observations demonstrate that rhythmic luminal expansion and contraction in the epididymal IS are accompanied by localized, ROCK-associated epithelial dynamics. While the contractile contribution of the surrounding smooth muscle remains important, our findings suggest that the epididymal epithelium may also participate in regulating local luminal geometry, potentially influencing the passive transport of spermatozoa through the proximal epididymis.

### Intermittent sperm passage transitions toward sustained luminal occupancy in the distal initial segment

We next investigated the spatiotemporal dynamics of sperm transport through the epididymal IS. In the proximal IS, spermatozoa were not continuously present within the imaging field. Instead, sperm-rich populations intermittently entered the lumen, remained visible for a period, and subsequently disappeared, leaving intervals during which few or no spermatozoa were detectable (**Fig. 5A,B; Video 9**). Notably, these intermittent appearances occurred despite ongoing cycles of luminal expansion and contraction, indicating that contractile activity was not invariably accompanied by sperm passage. To quantify this behaviour, we measured the fraction of the luminal detection band occupied by sperm-associated fluorescence over time (**Fig. 5C**). The resulting time series revealed distinct sperm-passage bouts interspersed with intervals during which spermatozoa were largely absent from the lumen. These observations demonstrate that sperm transport through the proximal IS occurs intermittently rather than as a continuous stream.

**Figure 5.**
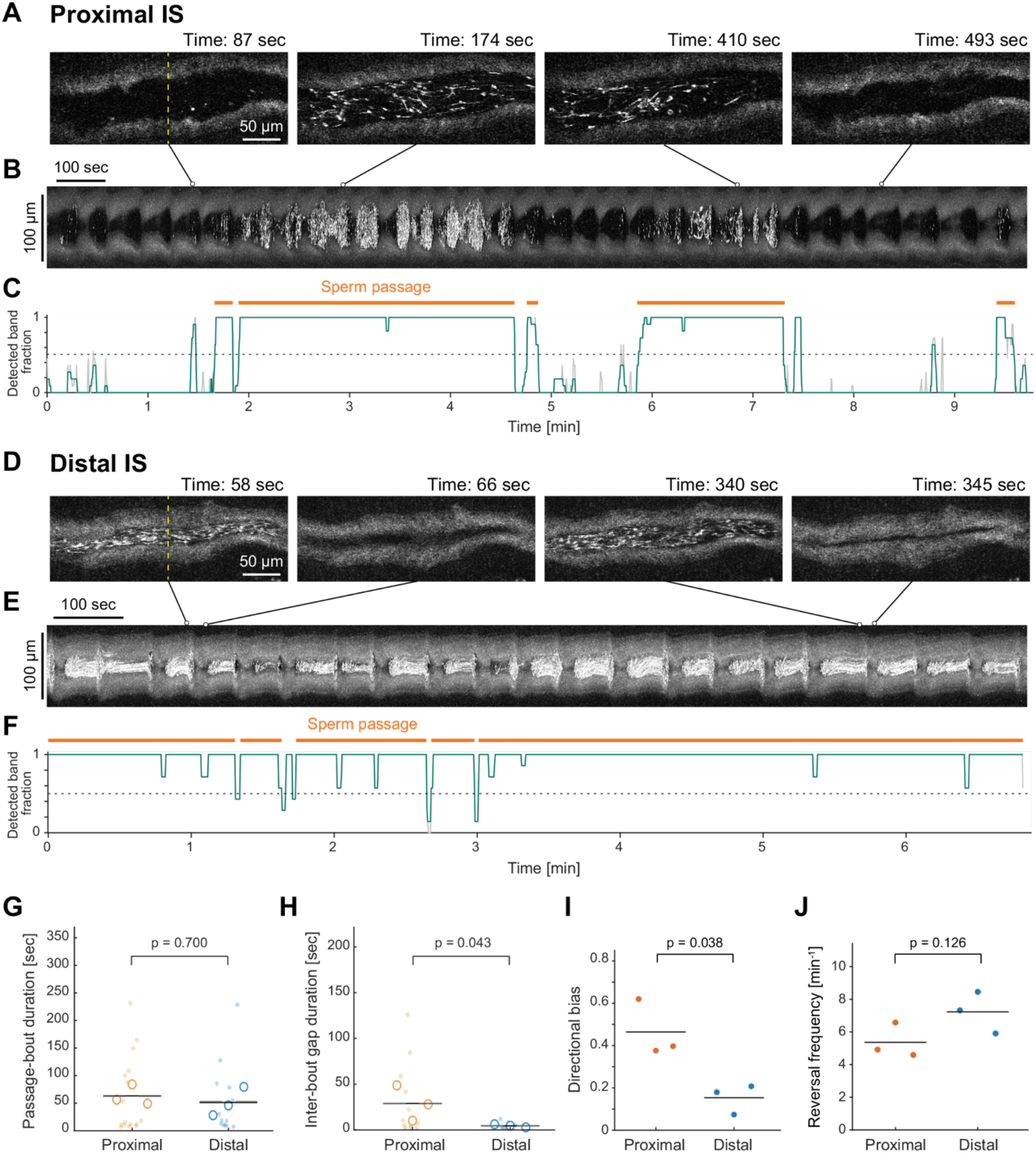
Intermittent sperm passage and directional dynamics in the epididymal initial segment. (A) Representative intravital two-photon images of the proximal epididymal initial segment (IS) at the indicated time points, showing intermittent appearance and disappearance of sperm within the lumen. The yellow dashed line indicates the position used for spatiotemporal kymograph analysis. Scale bar, 50 µm. (B) Kymograph maximum-intensity projection of the proximal IS shown in (A), illustrating intermittent sperm passage through the lumen. Horizontal and vertical scale bars indicate 100 sec and 100 µm, respectively. (C) Temporal changes in the detected-band fraction, quantifying sperm presence within the lumen in (B). The horizontal dashed line indicates the detection threshold, and orange bars mark the identified sperm-passage periods. (D–F) Corresponding intravital images (D), spatiotemporal projection (E), and sperm-passage analysis (F) for the distal IS. Scale bars and annotations are as in (A–C). (G,H) Quantification of sperm-passage bout duration (G) and inter-bout gap duration (H) in the proximal and distal regions. Filled circles represent individual bouts or gaps, and large open circles indicate the mean values for individual recordings. N=3, Welch’s t-tests, p=0.700 (G); p=0.043 (H). Solid black horizontal lines indicate the means of pooled events. (I,J) Comparison of directional bias (I) and flow reversal frequency (J) between proximal and distal IS regions. Horizontal lines indicate regional means. N=3, Welch’s t-tests, p=0.038 (I); p=0.126 (J).

We then examined the distal IS, closer to the caput epididymis, where spermatozoa were more densely distributed within the lumen (**Fig. 5D–F; Video 10**). In contrast to the proximal region, sperm-associated fluorescence was detectable throughout much of the recording, although brief reductions in the detected-band fraction occasionally interrupted these prolonged sperm-present periods (**Fig. 5E,F**). Thus, sperm passage remained temporally heterogeneous even in the more densely populated distal IS, but intervals without detectable sperm were less prominent. To quantify these regional differences, we measured the duration of individual sperm-passage bouts and the intervals between consecutive bouts. Although passage-bout durations did not differ significantly between proximal and distal regions (**Fig. 5G**), inter-bout gaps were significantly shorter in the distal IS (**Fig. 5H**). These results suggest that the regional increase in luminal sperm presence is associated primarily with reduced interruptions between successive sperm-passage events, rather than a marked prolongation of individual passage bouts.

Finally, we investigated whether the direction of sperm movement also differed along the IS. Time-lapse imaging revealed frequent reversals of luminal sperm movement, prompting us to quantify directional bias and reversal frequency. Directional bias was defined by the difference in cumulative movement duration between the two opposing directions, normalized by their sum, independently of anatomical orientation. Interestingly, directional bias was significantly greater in the proximal than in the distal IS (**Fig. 5I**), indicating that sperm movement preferentially occurred in one direction over the observation period in the proximal region, whereas movement in the distal region was more evenly distributed between opposing directions. Consistent with this observation, flow reversals tended to occur more frequently in the distal IS, although this difference was not statistically significant (**Fig. 5J**).

Together, these findings reveal a regional transition in sperm transport dynamics within the IS: sperm passage is relatively intermittent and directionally biased in the proximal region, whereas the distal region exhibits shorter sperm-absent intervals and more balanced bidirectional movement. This transition accompanies the progressive increase in luminal sperm abundance toward the caput epididymis, suggesting that regional modulation of sperm transport dynamics may contribute to sperm accumulation along the epididymal duct.

## DISCUSSION

Our observations suggest that sperm flagellar movements provide an indirect readout of luminal flow within seminiferous tubules. Small-amplitude flagellar fluctuations persisted between contractions in living mice but were attenuated postmortem, whereas pronounced reorientation accompanied tubular contractions. Given the limited motility of testicular spermatozoa, these movements likely reflect passive responses to local fluid motion, reminiscent of hydrodynamic alignment mechanisms underlying sperm rheotaxis (33, 34). Previous studies demonstrated that peritubular myoid cell contractions drive luminal transport and that attached sperm flagella undergo repeated directional reversals (8, 16). Interestingly, flagellar reorientation was more frequent in convoluted seminiferous tubules than in straight tubules, despite contractions occurring in both. This difference may reflect variations in local curvature and hydraulic resistance, as well as anatomical position along the transport pathway towards the rete testis (35). Notably, the Sertoli valve at the junction between seminiferous tubules and the rete testis prevents retrograde fluid flow, effectively acting as a flow rectifier (36). This raises the possibility that luminal flow dynamics also depend on proximity to the rete testis. Thus, the coupling between tubular contractions and luminal flow may vary regionally, potentially reflecting differences in tissue architecture and function.

Another striking observation was the intermittent passage of sperm clusters rather than a continuous stream. Spermiation occurs at a restricted stage of the seminiferous epithelial cycle, which is spatially organized into spermatogenic waves along the tubules (11). Such localized sperm release could generate discrete groups that remain temporarily associated during passive advection, without requiring active swimming or inter-sperm attraction. Their persistence would depend on local velocity gradients and dispersion within the confined lumen. This provides a simple physical explanation for how sustained sperm production can coexist with highly intermittent transport: the instantaneous sperm flux at a given position need not be constant, even when sperm production is maintained over longer timescales.

The transient disruption and recovery of sperm alignment, accompanied by local epithelial deformation, further suggest an interaction between luminal organization and tissue mechanics. The alignment of elongated sperm flagella can be described using nematic order, a framework widely applied to orientational organization and topological defects in active biological materials (24, 25, 37). However, unlike self-driven active nematics, the observed defect-like configurations may arise primarily from externally imposed fluid motion, local deformation, or geometric constraints. Whether their occurrence depends on particular stages of the seminiferous epithelial cycle or local tubule curvature remains an interesting question. The transient luminal widening associated with the passage of epithelial fragments further highlights the deformable nature of the transport pathway. These observations suggest that sperm organization and luminal geometry are dynamically coupled, although the underlying forces remain to be determined.

The physiological significance of luminal flow may also extend beyond sperm transport itself. Sertoli cells organize germ-cell positioning and retention through specialized adhesion structures and microtubule-based cytoskeletal networks (38, 39), while recent work has demonstrated their involvement in the temporal coordination of spermatogenesis (40). Hydrodynamic forces acting on attached sperm flagella, or mechanical stresses associated with luminal flow and pressure fluctuations, could therefore influence Sertoli-cell organization. Notably, experimental obstruction of seminiferous fluid outflow causes epithelial disorganization and spatially heterogeneous spermatogenic impairment (41, 42). Although these pathological perturbations do not establish a regulatory role for physiological flow, they raise the possibility that luminal mechanics contribute to maintaining the local architecture of the seminiferous epithelium and, potentially, the organization of spermatogenesis.

In the epididymal IS, rhythmic luminal expansion and contraction accompanied sperm transport, with distinct dynamics along the duct. Proximally, sperm-associated material passed intermittently through a sparsely occupied lumen, whereas downstream regions showed more persistent sperm occupancy and repeated bidirectional movement. From a fluid-mechanical perspective, local oscillatory displacement does not necessarily produce sustained directional transport; net movement depends on the spatiotemporal coordination of contractions, duct geometry, and boundary conditions. Such bidirectional dynamics could nevertheless promote redistribution of luminal contents and potentially influence sperm exposure to the epithelial microenvironment during early maturation (13). Similar back-and-forth transport has been reported in the mouse oviduct (3), suggesting that oscillatory flow may be a recurring feature of reproductive transport systems. The observed local ROCK-associated activity and epithelial dynamics further point to possible mechanical contributions from the duct epithelium, although their functional roles remain unresolved.

Several limitations should be considered. Our intravital recordings captured local, predominantly two-dimensional dynamics, and infrequently observed cluster-passage events cannot establish their frequency across the entire tubular network. Moreover, flagellar reorientation provides an indirect indication of fluid movement rather than a direct measurement of flow velocity or pressure. Future studies combining volumetric flow measurements, identification of seminiferous epithelial stages, mechanical perturbations, and quantitative modelling will be necessary to establish the underlying mechanisms. Nevertheless, our findings indicate that immature sperm transport is not simply continuous advection through passive ducts, but a spatially heterogeneous process arising from interactions among luminal contents, tissue geometry, and local contractile dynamics.

## MATERIALS AND METHODS

### Animals

All animal experiments were approved by the relevant institutional animal ethics committees (R22-0765, BR23-1140, and MedKyo 21043) and conducted in accordance with institutional and national guidelines for the care and use of laboratory animals. Pax2-LynVenus mice were generated and described previously (16, 23). Transgenic mice expressing a ROCK FRET biosensor were described previously (31). Mice were maintained under specific pathogen-free conditions on a 12-h light/dark cycle, with food and water available ad libitum. Adult male mice aged 8–20 weeks were used for all experiments.

### Intravital two-photon microscopy

Intravital two-photon imaging of the testis and epididymis was performed in anesthetized adult male mice, following previously established procedures (10), with modifications. Anesthesia was induced with 4–5% isoflurane using a SomnoSuite low-flow anesthesia system (Kent Scientific) and maintained by inhalation through a nose cone, with the isoflurane concentration adjusted to maintain an adequate surgical plane of anesthesia. Body temperature was maintained at 37 °C throughout surgical preparation and imaging using temperature-controlled heating devices (Tokai Hit). Following a small scrotal incision, the testis and epididymis were gently exteriorized while preserving their vascular connections. The exposed tissues were kept hydrated with sterile saline. Mice were then positioned on a heated microscope stage equipped with a customized metal plate containing a 40 × 21 mm opening, allowing the exposed testis or epididymis to rest against a #1 coverslip for inverted imaging. Animal positioning was adjusted according to the tissue region being examined to minimize mechanical disturbance. Two-photon imaging was performed using inverted multiphoton microscopes (AX R MP, Nikon; or FV1200MPE-IX83, Evident) equipped with a 25× silicone-immersion objective (NA 1.05, WD 0.55 mm, MRD73250, Nikon) or a 30× silicone-immersion objective (NA 1.05, WD 0.8 mm, UPLSAPO30XS, Evident). Excitation wavelengths were set to 945 nm for Pax2-LynVenus and 840 nm for the CFP donor of FRET biosensors, using a pulsed infrared laser (InSight DeepSee, Spectra-Physics). Three-dimensional image stacks and single-plane time-lapse sequences were acquired according to the experimental objectives.

### Postmortem time-lapse imaging

To compare luminal sperm flagellar dynamics between living and postmortem conditions, time-lapse two-photon imaging was performed in Pax2-LynVenus mice before and after euthanasia. Mice were euthanized by cervical dislocation under isoflurane anesthesia, in accordance with the approved animal protocol. Postmortem imaging was initiated within a few minutes after euthanasia in a nearby region of the same seminiferous tubule, under comparable imaging conditions. Temporal fluctuations in luminal sperm-associated fluorescence were quantified using the same image-processing procedures for living and postmortem recordings.

### Confocal three-dimensional microscopy

For three-dimensional imaging of the epididymis, freshly isolated epididymal tissues from Pax2-LynVenus mice were examined without fixation. The tissues were placed in a glass-bottom dish and gently sandwiched between the glass bottom and a coverslip to stabilize the specimen during imaging. Confocal imaging was performed using a Nikon AX R confocal microscope equipped with a 25× silicone-immersion objective (CFI Plan Apochromat Lambda S 25XC Sil, NA 1.05, WD 0.55 mm, MRD73250, Nikon). Three-dimensional image stacks were acquired at 10-µm z-intervals using 514-nm excitation to visualize the luminal architecture, sperm distribution, and epithelial organization of the epididymal initial segment and adjacent proximal caput.

### Histological imaging

Haematoxylin and eosin (H&E)-stained sections of the mouse epididymis were imaged using a brightfield microscope (BX53, Evident) equipped with a colour camera (DP28, model DP28-CU, Evident). Overview and magnified images were acquired using a 1.25× objective (PLAPON1.25X, #N1480100, Evident) and a 10× objective (UPLFLN10X2, #N5702900, Evident), respectively.

### Quantification of luminal flagellar texture fluctuations

Luminal flagellar dynamics in living and postmortem seminiferous tubules were quantified from time-lapse two-photon images using custom MATLAB scripts. Regions of interest (ROIs) encompassing the luminal flagellar texture were manually selected. Frame-wide intensity offsets were corrected, and potential scan-line artifacts were assessed from the correlation of row-wise intensity fluctuations between the two halves of each image, with correction applied when the correlation exceeded 0.2. No scan-line correction was required for the analyzed datasets. Images were processed without registration or drift correction and smoothed using a Gaussian filter (σ=1.1 pixels). Spatial fluctuations were quantified as the root-mean-square (RMS) intensity difference between consecutive frames. Squared intensity differences were spatially smoothed using a Gaussian filter (σ=2.5 pixels), averaged over consecutive frame pairs, and square-root transformed. The resulting RMS fluctuation maps were normalized by the spatial standard deviation of the time-averaged fluorescence intensity within each ROI and overlaid on the corresponding mean images using the turbo colormap. Temporal decorrelation was quantified as one minus the Pearson correlation coefficient between fluorescence intensity patterns separated by a given time lag, calculated over pixels within each ROI. Decorrelation was averaged over all available image pairs for each lag, ranging approximately from 3 to 40 s. For comparisons between living and postmortem conditions, mean decorrelation was calculated over time lags of approximately 3.3-16.5 s.

### Quantification of luminal sperm orientation

Local sperm orientation within seminiferous tubules was quantified from intravital two-photon time-lapse images using custom MATLAB scripts. The luminal region of interest (ROI) and longitudinal tubule axis were manually defined for each recording. Images were background-subtracted using Gaussian filtering (σ = 8 pixels) and contrast-enhanced using contrast-limited adaptive histogram equalization (CLAHE). Local orientation was estimated using a structure-tensor approach, with Gaussian smoothing (σ = 1.1 pixels) and a tensor integration scale of σ = 5 pixels. Pixels with orientation coherence below 0.35 or gradient energy below the 20th percentile were excluded, together with a 6-pixel region adjacent to the luminal boundary. Orientations were expressed relative to the longitudinal tubule axis, with 90° corresponding to longitudinal alignment and -90° or 90° to transverse alignment. Orientation angles were binned at 5° intervals between -90° and 90°, and the fraction of valid pixels within each bin was calculated for each frame to obtain temporal distributions of sperm orientation. Because orientation was determined from image texture, the measurements were apolar and did not distinguish sperm head-to-tail polarity or movement direction.

### Quantification of seminiferous tubule contractions and sperm orientation flips

Contractions and sperm orientation flips were manually quantified from intravital time-lapse recordings of convoluted and straight seminiferous tubules. Contractions were identified from visible deformation of the tubule wall, whereas orientation flips were defined as visually detectable changes in the predominant orientation of luminal sperm texture. Events were counted separately for each recording, and their frequencies were calculated by dividing the event counts by the corresponding recording duration. For comparisons between convoluted and straight tubules, pooled event rates were calculated as the total number of events divided by the cumulative observation time for each group.

### Quantification of sperm nematic order and epithelial feature movement

Spatial organization of luminal sperm was characterized using nematic analysis of local orientations obtained by the structure-tensor method described above. For visualization of orientation fields, luminal ROIs were manually selected, and local orientations were estimated using Gaussian image smoothing (σ=1 pixel) and structure-tensor smoothing (σ=5 pixels). Orientations were treated as apolar and represented by colour-coded maps and local director lines. Putative nematic defects were identified from the winding of the local orientation field around closed contours within the lumen and visually inspected to assess their consistency with half-integer topological defects. To quantify temporal changes in sperm alignment, a fixed luminal ROI was automatically determined from the temporal median projection of each time-lapse sequence and applied to all frames. Local orientations were estimated using Gaussian image smoothing (σ=1 pixel) and structure-tensor smoothing (σ=4 pixels), excluding pixels with orientation coherence below 0.18. The global nematic order parameter was calculated for each frame as

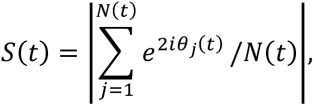

where *θ*_j_(*t*) represents the local sperm orientation and *N*(*t*) is the number of valid pixels within the ROI. The order parameter ranges from 0 (disordered orientation) to 1 (perfect alignment). To examine the relationship between sperm alignment and epithelial movement, the positions of an epithelial feature were tracked over time. Nematic order and feature velocity were aligned by frame number and plotted as time series. Moving averages were applied for visualization.

### Quantification of luminal expansion-contraction dynamics

Luminal expansion-contraction dynamics in the epididymal initial segment were quantified from intravital two-photon time-lapse images using custom MATLAB scripts. Apparent luminal width was measured from mean-intensity kymographs by automatically tracking the opposing luminal interfaces, identified from fluorescence intensity gradients along the epithelial boundaries. Temporal continuity constraints and smoothing were applied to reduce tracking fluctuations. Relative changes in luminal width were calculated with respect to the median width over the recording. Expansion-contraction cycles were identified from smoothed luminal width time series using local maxima and minima, with minimum peak prominence and contraction amplitude of 5 µm and minimum peak separation of 14 s. Each complete cycle was defined by two consecutive width minima separated by a maximum. Cycle frequency was calculated from the mean interval between consecutive minima, and contraction amplitude was defined as the difference between the maximum width and the subsequent minimum.

### Quantification of ROCK activity and local epithelial dynamics

ROCK activity in the epididymal epithelium was monitored using a genetically encoded FRET biosensor consisting of a CFP donor and YFP acceptor linked by a ROCK-responsive substrate and phospho-binding domain. CFP and FRET fluorescence images were processed using custom MATLAB scripts. Briefly, images were denoised with a 3×3 median filter, followed by independent background subtraction for each channel. Saturated pixels and pixels with insufficient fluorescence were excluded. ROCK reporter activity was quantified using the FRET/CFP intensity ratio. Relative changes were calculated by subtracting the baseline ratio, defined as the median over the first five frames, and normalizing the difference to this baseline value. Local ROCK activation hotspots were identified automatically from spatially coherent, transient increases in the normalized ratio. A distant control region was selected based on comparable baseline CFP intensity and FRET/CFP ratio. Local epithelial dynamics were quantified independently from temporal changes in CFP fluorescence texture. Following correction for global intensity fluctuations, local image decorrelation was calculated as one minus the normalized cross-correlation between fluorescence patterns. Decorrelation was assessed relative to the median of the first five frames and between frames separated by two time steps. Frame-wide changes were subtracted to isolate localized texture fluctuations. Temporal changes were quantified within automatically selected epithelial regions and compared with distant control regions of similar baseline fluorescence and texture characteristics. Three-frame moving averages were used for visualization.

### Kymograph-based analysis of sperm presence, passage-bout duration

Maximum-projection kymographs were generated from time-lapse images, with time along the horizontal axis and spatial position across the duct along the vertical axis. A narrow detection band was positioned along the luminal center to minimize contributions from epithelial fluorescence. Sperm-associated fluorescence was identified based on local intensity and texture features relative to the temporal background, followed by morphological filtering. The fraction of detected pixels within the band was calculated for each frame to obtain a time series of sperm presence. Detection thresholds were adjusted for individual recordings based on visual inspection of the kymographs and corresponding detection overlays. The resulting time series was smoothed using a 9-frame moving median, and sperm passage bouts were defined as continuous intervals exceeding a sample-specific threshold. Brief interruptions of up to three frames were merged, and intervals shorter than 5 s were excluded. Passage-bout duration was calculated from the number of consecutive frames within each bout, whereas inter-bout gap duration was defined as the time between successive bouts.

### Quantification of sperm flow direction and directional persistence

Sperm movement direction was manually annotated from time-lapse recordings by identifying the start and end frames of intervals showing leftward, rightward, or uncertain movement due to absence of luminal materials. Because left and right were defined relative to the image orientation, directional comparisons were independent of the anatomical orientation of each recording. Directional bias was calculated as *B* = |*T_L_* − *T_R_*|/(*T_L_* + *T_R_*) , where *T_L_* and *T_R_* represent the cumulative durations of leftward and rightward movement, respectively. A value of 0 indicates equal durations in both directions, whereas 1 indicates exclusively unidirectional movement. Directional persistence was defined as the median duration of uninterrupted movement in the same direction, with consecutive intervals of identical direction merged and sperm-absent periods treated as interruptions. Flow reversals were identified as direct transitions between opposite directions without intervening sperm-absent frames. Reversal frequency was calculated as the number of reversals per minute of sperm-present time.

### Statistical hypothesis testing

The numbers of analyzed events (n) and biological tissue samples (N) are indicated in the figure legends. No statistical methods were used to predetermine sample sizes, and no randomization was performed. Statistical tests, sample sizes, and corresponding p-values are specified in the figure panels and legends. Unless otherwise stated, two-sided statistical tests were performed, with p < 0.05 considered statistically significant.

### Software and data visualization

Digital image processing, quantitative analysis, and visualization were conducted using MATLAB R2024b (MathWorks), ImageJ (National Institutes of Health), and ParaView (Kitware).

### Use of generative AI

ChatGPT (OpenAI, GPT-6) was used for sentence-level language editing. All revisions were reviewed and approved by the authors.

## ACKNOWLEDGEMENTS

K.A. was supported by the Support for Pioneering Research Initiated by the Next Generation (SPRING) program of the Japan Science and Technology Agency (JST). S.T. was supported by the Shinshu University Overseas Research Support Program. T.H. was supported by the Singapore Ministry of Education (MOE) Academic Research Fund (AcRF) Tier 2 (MOE-T2EP30223–0010) and Tier 3B (MOE-MOET32025-0002), the National Research Foundation, Singapore (NRF) under its Mid-sized Grant (NRF-MSG-2023–0001), and the Hakubi Fellowship Program of Kyoto University. We thank all members of the laboratory for their helpful discussions.

## AUTHOR CONTRIBUTIONS

Conceptualization: TO, MI, TH Methodology: SL, TS, GC, TH Investigation: SL, TS, GC, KA, TH Formal analysis: SL, TS, TH Visualization: SL, TS, TH Writing – original draft: SL, TS, GC, TH Writing – review & editing: TO, MI, ST, TH Supervision: TH Funding acquisition: TH Resources: TH

## DATA AVAILABILITY

Data collected for this study will be made publicly available via the digital institutional repository of the National University of Singapore.

## VIDEO LEGENDS

**Video 1. Sperm flagellar fluctuations in living and postmortem seminiferous tubules.**

Time-lapse two-photon images showing persistent small-amplitude fluctuations of sperm flagella in living mice (left) and markedly reduced fluctuations under postmortem conditions (right).

**Video 2. Sperm orientation in the convoluted seminiferous tubule.**

Intravital two-photon imaging showing repeated changes in luminal sperm flagellar orientation associated with seminiferous tubule contractions.

**Video 3. Sperm orientation in the straight seminiferous tubule.**

Intravital two-photon imaging showing relatively stable sperm flagellar orientation despite detectable tubule contractions.

**Video 4. Intermittent transport of sperm clusters in the seminiferous tubule**.

Intravital two-photon imaging showing a reversal in local luminal motion followed by the entry and passage of sperm clusters through a convoluted seminiferous tubule.

**Video 5. Transport of epithelial fragments through the seminiferous tubule.**

Intravital two-photon imaging showing the passage of epithelial fragments accompanied by transient changes in luminal morphology.

**Video 6. Transient disruption of sperm alignment and associated epithelial deformation.**

Intravital two-photon imaging showing transient disruption and subsequent recovery of luminal sperm alignment, accompanied by localized deformation of the seminiferous epithelium.

**Video 7. Rhythmic luminal expansion and contraction in the epididymal initial segment.**

Intravital two-photon imaging showing repeated narrowing and widening of the lumen in the epididymal initial segment.

**Video 8. Local ROCK activation and epithelial dynamics in the epididymal initial segment.**

Intravital two-photon imaging showing ROCK activity (left) and local epithelial dynamics (right), revealing transient ROCK activation associated with localized changes in epithelial organization.

**Video 9. Sperm passage in the proximal initial segment.**

Intravital two-photon imaging showing intermittent appearance and disappearance of sperm-rich luminal contents, separated by intervals with few or no detectable spermatozoa.

**Video 10. Sperm passage in the distal initial segment.**

Intravital two-photon imaging showing prolonged sperm presence within the lumen, occasionally interrupted by brief sperm-poor intervals.

